# Inhibitory weights creep under symmetric inhibitory STDP in recurrent spiking networks

**DOI:** 10.64898/2026.12.19.775442

**Authors:** Basile Confavreux, Everton J. Agnes, Chaitanya Chintaluri, Tim P. Vogels

**Affiliations:** Institute of Science and Technology Austria, Klosterneuburg, Austria; Biozentrum, University of Basel, 4056 Basel, Switzerland; Gatsby Computational Neuroscience Unit, University College London, London, UK

## Abstract

Synaptic plasticity at excitatory-to-excitatory synapses is commonly thought to be the basis for learning and memory. In a complementary role, plasticity at inhibitory-to-excitatory (I-to-E) synapses can stabilize and decorrelate excitatory activity in recurrent spiking networks. Here, we show that over long timescales (hours to days), a widely used symmetric Hebbian inhibitory rule causes a slow but consistent increase of a subset of I-to-E weights long after the network activity has stabilized, which we call *weight creep*. The main analytical tool to study plasticity in spiking networks, mean-field theory, does not capture this phenomenon, as it assumes homogeneous neural populations with independent, asynchronous and irregular spike trains. Weight creep is absent with weak recurrence and in a feedforward network with matched inputs. It also vanishes when every neuron receives the same number of connections, even though this network has the same mean connectivity, and thus the same mean-field description, as the network with weight creep. The creeping inhibitory synapses are strong, target excitatory neurons that receive few inhibitory spikes, and show an excess of post-before-pre spike pairs. Most of their potentiation comes from post-before-pre pairs, which cannot reduce postsynaptic firing, and total potentiation exceeds depression by a few percent, a small imbalance that accumulates over long periods. Removing this post-before-pre potentiation, with the other parameters of the rule adjusted to leave the mean-field prediction unchanged, largely removes the weight creep, at the cost of higher excitatory rates. Overall, our results show that choices that are equivalent in mean-field theory, such as how sparse connectivity is drawn or the exact shape of the plasticity rule, can determine the stability of inhibitory weights over long timescales.

**Author summary:** Synapses in the brain change with activity, and computer models of brain circuits use mathematical rules to describe these changes. One widely used rule adjusts inhibitory synapses so that neurons settle at a steady, low level of activity. It is usually tested in simulations that cover minutes to hours. We simulated networks with this rule for several days and found that, although activity settled quickly, some inhibitory synapses never stopped growing. We call this weight creep. It happened at synapses onto neurons that receive little inhibition, where the rule strengthens the synapse in response to inhibition that arrives too late to affect the neuron’s activity. Weight creep disappeared when every neuron received the same number of connections, even though the standard theory treats that network and the original one as identical. It was also largely removed by a version of the rule that ignores late-arriving inhibition, at the cost of higher activity. Our results show that modelling choices usually regarded as equivalent can decide whether a network’s synapses are stable over long periods.

---

Synaptic plasticity is widely considered to be a key mechanism to enable animals to flexibly learn and forget new associations and behaviors throughout their lifetime^1,2^. Starting from Hebb’s hypothesis^3^, a plethora of mechanisms have been postulated theoretically or observed experimentally, involving pre- and postsynaptic firing-rates^4–6^, as well as other synaptic variables, such as spike times (Spike-Timing Dependent Plasticity, STDP^5–12^), membrane potential^10^, calcium concentrations^13^, neuromodulators^14^, activities of neighboring synapses^11^ and bursts^15^. In particular, plasticity at inhibitory-to-excitatory (I-to-E) synapses was proposed to play a homeostatic, stabilizing role on network activity^16–18^, and simple STDP rules were shown to be able to robustly stabilize strongly coupled recurrent spiking networks^11,19–22^. These rules are typically tested in simulations lasting minutes to hours (but see^23^ for excitatory STDP), whereas synapses in the brain must remain stable for days or longer. A rule that stabilizes firing rates in a short simulation may still let individual weights drift slowly. Such drift matters even when firing rates are unaffected. Weights that keep growing eventually reach their bound, where the rule no longer controls them, and any structure stored in the inhibitory weights, such as co-tuning with excitation, is slowly overwritten by changes unrelated to the input.

Experiments have reported symmetric Hebbian windows at inhibitory synapses^24,25^ as well as asymmetric ones^26^, and different interneuron types projecting onto the same pyramidal cells can follow different rules^27^, a situation explored in models with two plastic inhibitory populations^28^. For independent spike trains, symmetric and asymmetric rules with the same total potentiation are equivalent^19^, although the temporal structure of the kernel changes the learning dynamics at single synapses^29^. What each shape is for in recurrent networks remains unclear.

Analytically, synaptic plasticity has mostly been studied under the prism of mean-field theory, which typically assumes homogeneous neural populations with independent, asynchronous-irregular spike trains^19,30–32^. Connectivity data, however, reveal substantial heterogeneity^33–35^, and excitation and inhibition onto single neurons are tightly correlated in vivo^36^. In network models, sparse connectivity is usually drawn either with a fixed connection probability, so that the number of incoming connections varies from neuron to neuron^19,37^, or with the same number of incoming connections for every neuron^38^. These two choices have the same mean connectivity, but the distribution of the number of incoming connections is known to shape network activity^38,39^. Heterogeneous connectivity shapes pairwise correlations in ways that mean-field descriptions do not capture^40^, and spike-timing-dependent rules are, by construction, sensitive to such correlations. Indeed, we observed a divergence between the predictions by mean-field theory and simulations when considering a simple symmetric Hebbian inhibitory plasticity rule^19^ stabilizing network dynamics over longer timescales (hours to days). Specifically, in some cases, we noticed a slow but consistent ramping up of a subset of I-to-E weights, with no apparent consequences on the network activity, which we call *weight creep*.

Previous work has investigated the effect of STDP on network correlations, but only on E-to-E synapses^41,42^, or on short timescales^43^. Recent work has analyzed how the temporal kernel of inhibitory spike-timing-dependent plasticity (iSTDP) at I-to-E synapses shapes excitatory-inhibitory connectivity motifs^44^, and how that of excitatory STDP shapes connectivity motifs among excitatory neurons^45^. Here, we show that this weight creep occurs in strongly coupled recurrent networks with heterogeneous in-degree, at strong synapses where most potentiation comes from postsynaptic spikes that precede presynaptic ones. It vanishes when every neuron receives the same number of connections, even though this network has the same mean connectivity, and thus the same mean-field description, as the network with weight creep. We further show that removing post-before-pre potentiation from the rule, with the other parameters adjusted to leave the mean-field prediction unchanged, largely removes the weight creep but raises excitatory rates.

## I. Results

### Weight creep under symmetric iSTDP in strongly coupled recurrent spiking networks

We considered a recurrent spiking network of 10,000 conductance-based leaky integrate-and-fire excitatory and inhibitory neurons. Each pair of neurons was connected independently with a probability of 2%, so that the number of incoming connections varied from neuron to neuron, and recurrent weights were strong (see Methods). The I-to-E weights, *w*^*I*→*E*^, were plastic, obeying the iSTDP rule proposed by Vogels, Sprekeler et al.^19^:

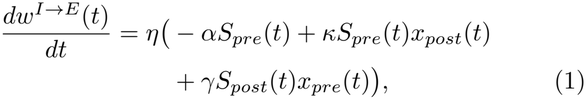

where *η* is a learning rate, *S*_*k*_(*t*) is the spike-train of neuron *k*, and the variables *x*_*pre*_(*t*) and *x*_*post*_(*t*) are synaptic traces that keep track of past pre- and postsynaptic spikes, with a time-constant of 20 ms, while *α, κ*, and *γ* are nonnegative parameters controlling the shape of the STDP curve. The rule is symmetric for *κ* = *γ*, which we used unless stated otherwise. The mean-field analysis, in which all quantities are averaged, pre- and postsynaptic spike trains are assumed to be independent, and the equilibrium point is considered (for averaged Equ. 1 equal to zero), results in a target firing rate for the postsynaptic neurons, *r*_*post*_:

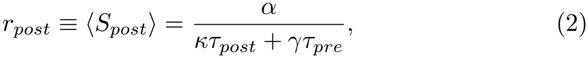

where ⟨·⟩ indicates averaging over time, and *τ*_*pre*_ and *τ*_*post*_ are the time constants of the traces *x*_*pre*_ and *x*_*post*_.

First, we show that recurrent spiking networks with a symmetric iSTDP rule (Fig. 1A) can exhibit stable firing rates of excitatory neurons around a preset target value (3 Hz from Equ. 2, approx. 4.5 Hz in practice; see Methods) after a few hours of simulations (Fig. 1B,C), with irregular and asynchronous spiking (Fig. 1D,E), as reported in previous studies^19,21,22^. Once stable network activity was established, it remained stable over the remainder of the 4 days of simulation (Fig. 1C). However, we noticed that the mean and standard deviation of the I-to-E weights continued to increase long after the steady state of the activity had been reached (Fig. 1F). This gradual weight creep was slow: the mean grew roughly logarithmically in time (Fig. 1F,G). Both mean and standard deviation were still increasing after 8 days of simulation (Supp. Fig. 1). The increase was carried by the strongest weights: the largest weights kept growing while randomly chosen weights remained stable (Fig. 1G), and the upper tail of the weight distribution kept extending (Fig. 1H), with positive weight changes outweighing negative ones on every day of the simulation (Fig. 1I). When the strongest 10% of the weights were excluded, the mean and standard deviation of the remaining weights increased by only approx. 1% and 7% between day 1 and day 4 (Supp. Fig. 2). Importantly, weight creep persisted when the Poisson inputs were replaced by a constant current (Supp. Fig. 3), and occurred at weights far below those at which Euler integration becomes inaccurate (Supp. Fig. 4).

**Fig. 1.**
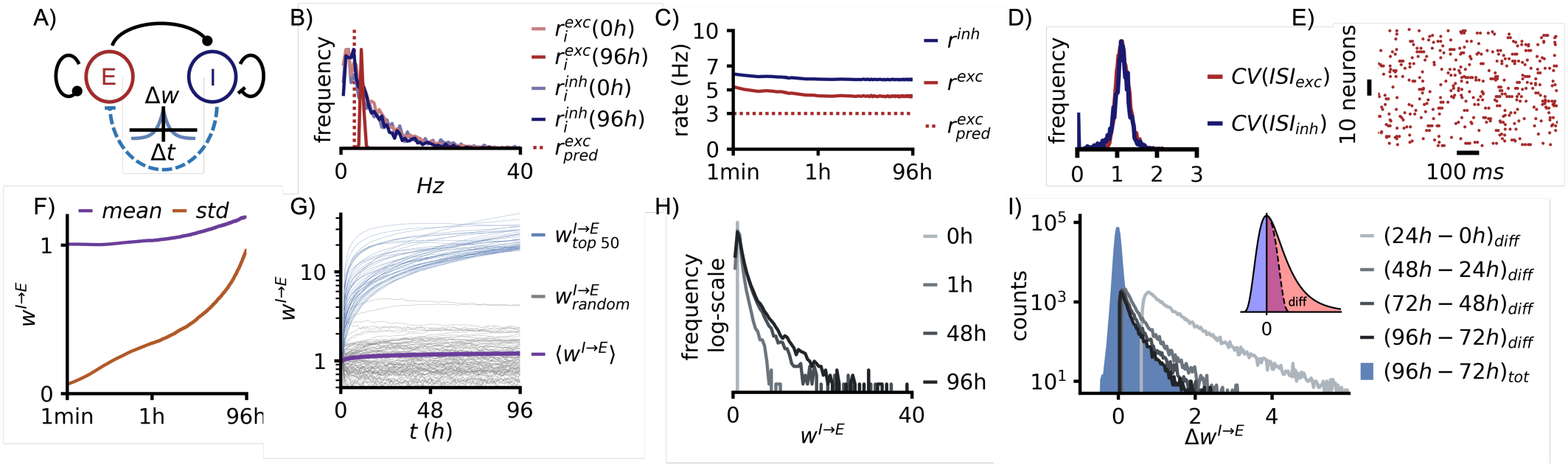
Weight creep under symmetric iSTDP in recurrent spiking networks. **A**: Recurrent spiking network simulated for four days with a symmetric Hebbian inhibitory plasticity rule at the I-to-E synapses (dashed line). **B**: Distribution of the firing rate of excitatory and inhibitory neurons over the first 10 s and the final 10 s of simulation. Dotted line: target rate for excitation, as in C. **C**: Firing rate of the excitatory and inhibitory populations (logarithmic x-axis), and target rate for excitation predicted by mean-field analysis (dotted line). **D**: Distribution of the coefficient of variation of the inter-spike intervals (cv(ISI)) of excitatory and inhibitory neurons at the end of the simulation. **E**: Raster plot of 100 random excitatory neurons over the final second of simulation. **F**: Evolution of the mean and standard deviation of the I-to-E weights during the simulation (logarithmic x-axis). **G**: Evolution of individual I-to-E weights (logarithmic y-axis), either picked at random in grey or the top 50 weights in blue. Purple: mean of all I-to-E weights. **H**: Evolution of the weight distribution of the I-to-E connectivity (logarithmic y-axis). **I**: Blue: distribution of I-to-E weight changes over the last 24 h of simulation (logarithmic y-axis). Shades of grey: difference between the positive and negative parts of the distribution of I-to-E weight changes (illustrated in the inset), computed for each day of the simulation.

In order to quantify the amount of weight creep undergone throughout a simulation, we defined two metrics that associated to each network the relative changes in mean and standard deviation of the entire I-to-E connectivity at day 4 versus day 1:

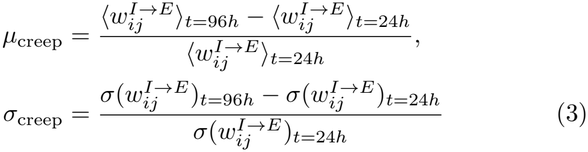

Note that if the weights had reached the maximum allowed value (*w*_max_ = 100), *µ*_creep_ was set to 1 instead of 0 for consistency. For the reference network, *µ*_creep_ ≈ 0.06 and *σ*_creep_ ≈ 0.37.

### Weight creep is localized to high-firing excitatory neurons that receive few inhibitory spikes

We investigated the interplay between the neuronal and weight dynamics in the network shown in Fig. 1, long *after* the neuronal activities had reached steady state (during the final hour of simulation). The excitatory neurons receiving the highest inhibitory weights on average were the ones with the highest firing rates (Fig. 2A). Larger inhibitory weights onto these neurons were expected, as the iSTDP rule can be seen as bringing all excitatory neurons to a target value^19^, starting from a wide distribution of firing rates (Fig. 1B, 0 h). Some excitatory neurons initially had high firing rates and thus required more inhibition to decrease their firing rate toward the target value. However, the rule would then also be expected to bring these neurons to the same firing rate as the others, which was not the case. Moreover, the inhibitory neurons maintained a wide range of firing rates throughout the simulation (Fig. 1B), but iSTDP preferentially potentiated the outgoing weights from inhibitory neurons with firing rates around 1 Hz (Fig. 2B). Thus, not all inhibitory neurons were potentiated equally by iSTDP during the simulation. Surprisingly, when computing the average recurrent excitation and inhibition received by each excitatory neuron during the last day of simulation (total excitation and total inhibition), it appeared that the excitatory neurons with the highest firing rates were receiving disproportionately high amounts of inhibition (Fig. 2C).

**Fig. 2.**
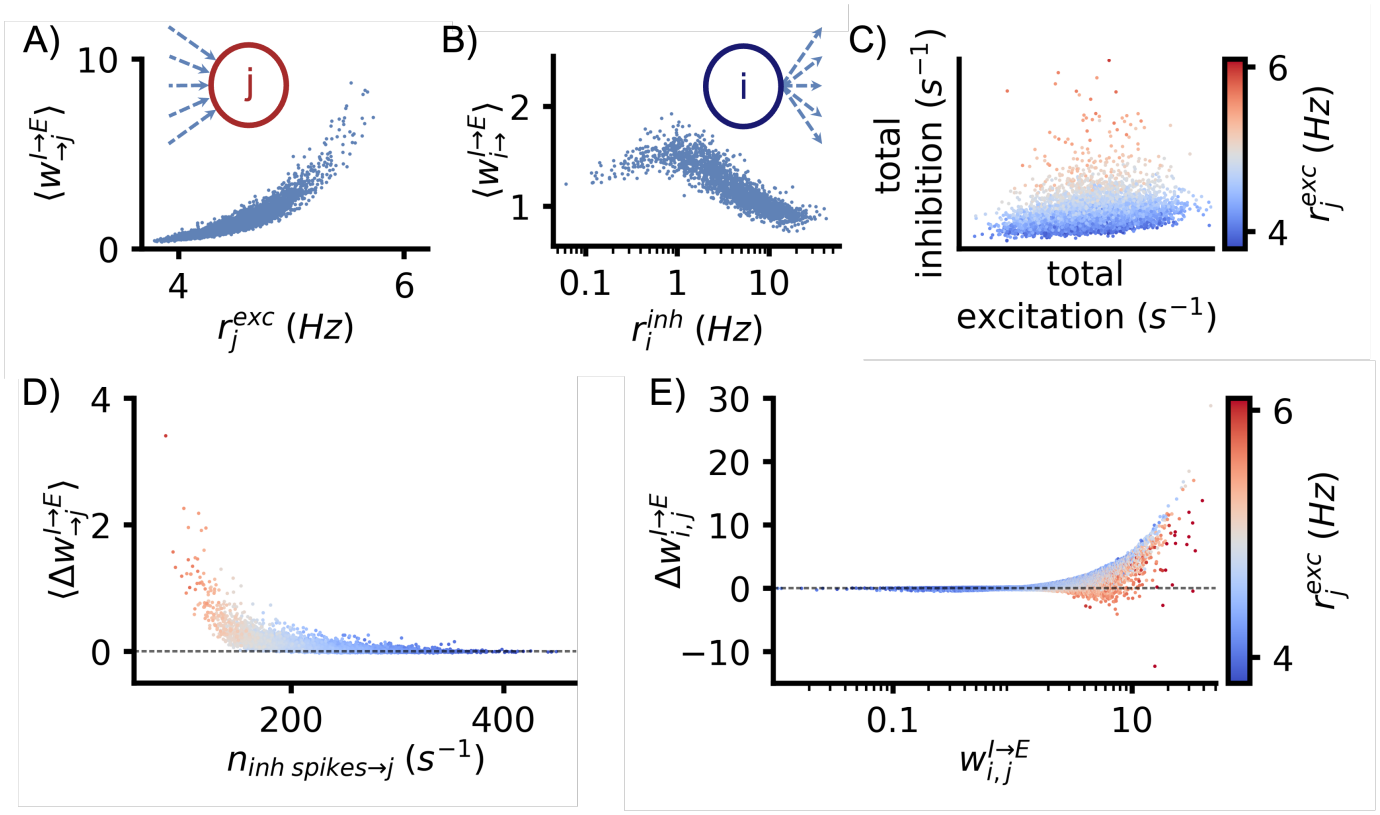
Weight creep is localized to high-firing excitatory neurons that receive few inhibitory spikes. **A**: Averaged incoming I-to-E weights of each excitatory neuron plotted versus the mean firing rate of that neuron after 96 h of simulation. **B**: Averaged outgoing I-to-E weights of each inhibitory neuron plotted versus the mean firing rate of that neuron after 96 h of simulation (logarithmic x-axis). **C**: Total inhibition 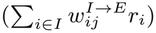 versus total excitation 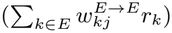 received by each excitatory neuron *j*, color-coded by its firing rate. **D**: Mean incoming weight change (*w*_*ij*_ (96*h*) *− w*_*ij*_ (24*h*)) of each excitatory neuron versus the number of inhibitory spikes it received per second, color-coded by its firing rate (color scale as in E). **E**: Weight change of individual I-to-E synapses between 24 h and 96 h versus their weight after 96 h of simulation (logarithmic x-axis), color-coded by the firing rate of the postsynaptic (excitatory) neuron.

We then defined the amount of weight creep undergone by each individual synapse during the simulation by comparing its value at 24 h and 96 h. Note that both time points chosen were long after the network activity had reached a steady state. We plotted the number of inhibitory spikes received per second by each excitatory neuron in the network: creeping synapses projected to the excitatory neurons receiving the fewest inhibitory spikes, and these excitatory neurons were correspondingly the highest firing neurons in the network once the activity had reached steady state (Fig. 2D). The number of inhibitory spikes received by a neuron is the product of its number of incoming inhibitory connections and the mean firing rate of its presynaptic inhibitory neurons, so the excitatory neurons receiving the fewest inhibitory spikes had few incoming inhibitory connections, slowly firing presynaptic neurons, or both. Weight creep affected preferentially the large inhibitory weights in the network, which projected to the highest firing excitatory neurons, although some of these large weights decreased (Fig. 2E). Overall, we established that the weight creep phenomenon took place at the incoming synapses of some excitatory neurons in the network, which were firing furthest above the target imposed by iSTDP (Fig. 2D,E), despite already receiving disproportionately more recurrent inhibition relative to recurrent excitation on average (Fig. 2C). These highly active excitatory neurons received the fewest inhibitory spikes per second, but through the largest inhibitory weights (Fig. 2A,D,E). These analyses on “average inputs” were not sufficient to understand the observed weight creep phenomenon, and needed to be unpacked to investigate how iSTDP could fail to stabilize some excitatory neurons in the network.

### Not all networks stabilized by iSTDP exhibit weight creep

We first verified that no weight creep took place in a feedforward network simulation, in which a postsynaptic excitatory neuron received the same average amounts of recurrent excitation, inhibition, and external drive as in the strong-recurrent network from Fig. 1, but without any recurrent correlations (Fig. 3A–D). Since Fig. 2 suggested that the weight creep took place in synapses projecting to excitatory neurons receiving few inhibitory spikes, we repeated the feedforward simulation with various numbers of presynaptic inhibitory neurons (Fig. 3E,F). The iSTDP rule stabilized the postsynaptic neuron with as few as approx. 5 inhibitory inputs at 6 Hz. With fewer inputs, the inhibitory weights exhibited weight creep or reached their maximum allowed value, while the postsynaptic neuron fired well above the target (Fig. 3E,F). This limit of approx. 30 inhibitory spikes per second is at least two to three times lower than the number of inhibitory spikes received by the neurons whose synapses undergo weight creep in the recurrent simulation from Figs. 1 and 2. Therefore, a low number of inhibitory spikes can lead to weight creep on its own, but was not alone responsible for the weight creep observed in the recurrent network in Fig. 1.

**Fig. 3.**
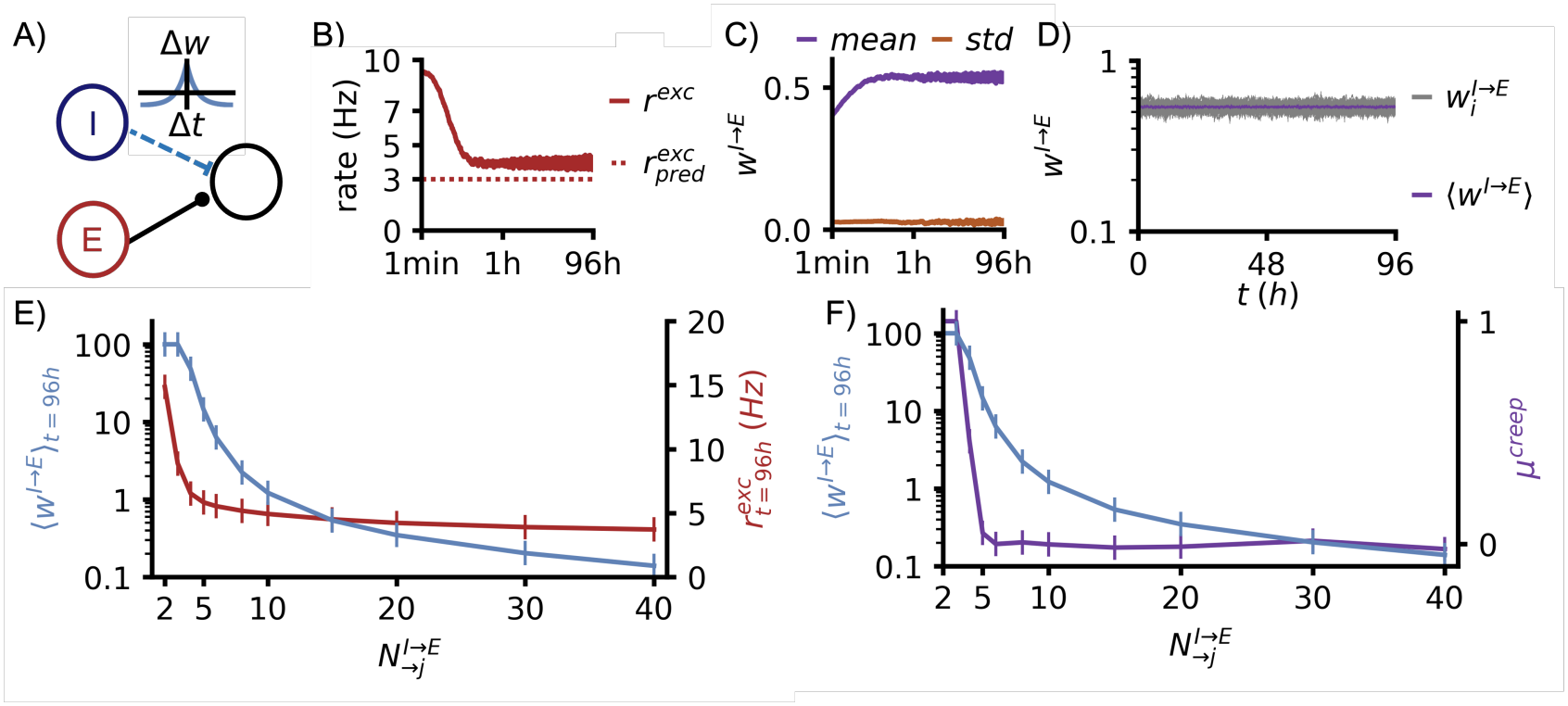
In a feedforward network, weight creep under symmetric iSTDP appears only with few inhibitory inputs. **A**: Feedforward network: single postsynaptic neuron with Poisson inputs simulated for 96 h with plastic inhibitory connections (dashed line). The initial weights were chosen to be equivalent to the ones in the recurrent network shown in Fig. 1. **B**: Evolution of the firing rate of the postsynaptic neuron (logarithmic x-axis). Dotted line: target rate predicted by mean-field analysis. **C**: Evolution of the mean and standard deviation of the I-to-E weights (logarithmic x-axis). **D**: Evolution of individual I-to-E weights (grey), and their average (purple; logarithmic y-axis). **E**: Parameter sweep of the number of inhibitory synapses (all other parameters fixed). Average final inhibitory weights (blue, logarithmic axis) and final firing rate of the postsynaptic neuron (red). **F**: Same sweep as in E: average final inhibitory weights (blue) and creep metric on the mean weights (purple; see Equ. 3), which was set to 1 when the weights reached their maximum value.

Interestingly, the weight creep phenomenon also vanished in a recurrent network in which all the recurrent weights (E-to-E, E-to-I, I-to-I, and initial I-to-E weights) were scaled down by a factor 10 (Fig. 4A–D). Note that in addition to the absence of weight creep, inhibition was firing at higher rates than in the strong-recurrent simulation (Fig. 4B). We thus mapped more systematically the influence of the magnitude of recurrent synapses on the observed weight creep (Fig. 4E,F). Weight creep appeared to be positively correlated with the strength of the recurrent weights (Fig. 4E). This was not merely a byproduct of changing how input-driven the network was (Fig. 4F)—as the input strengths were constant during the sweep—since increasing the external drive to the network for a fixed recurrent strength did not reduce the amount of weight creep observed (Supp. Fig. 5).

**Fig. 4.**
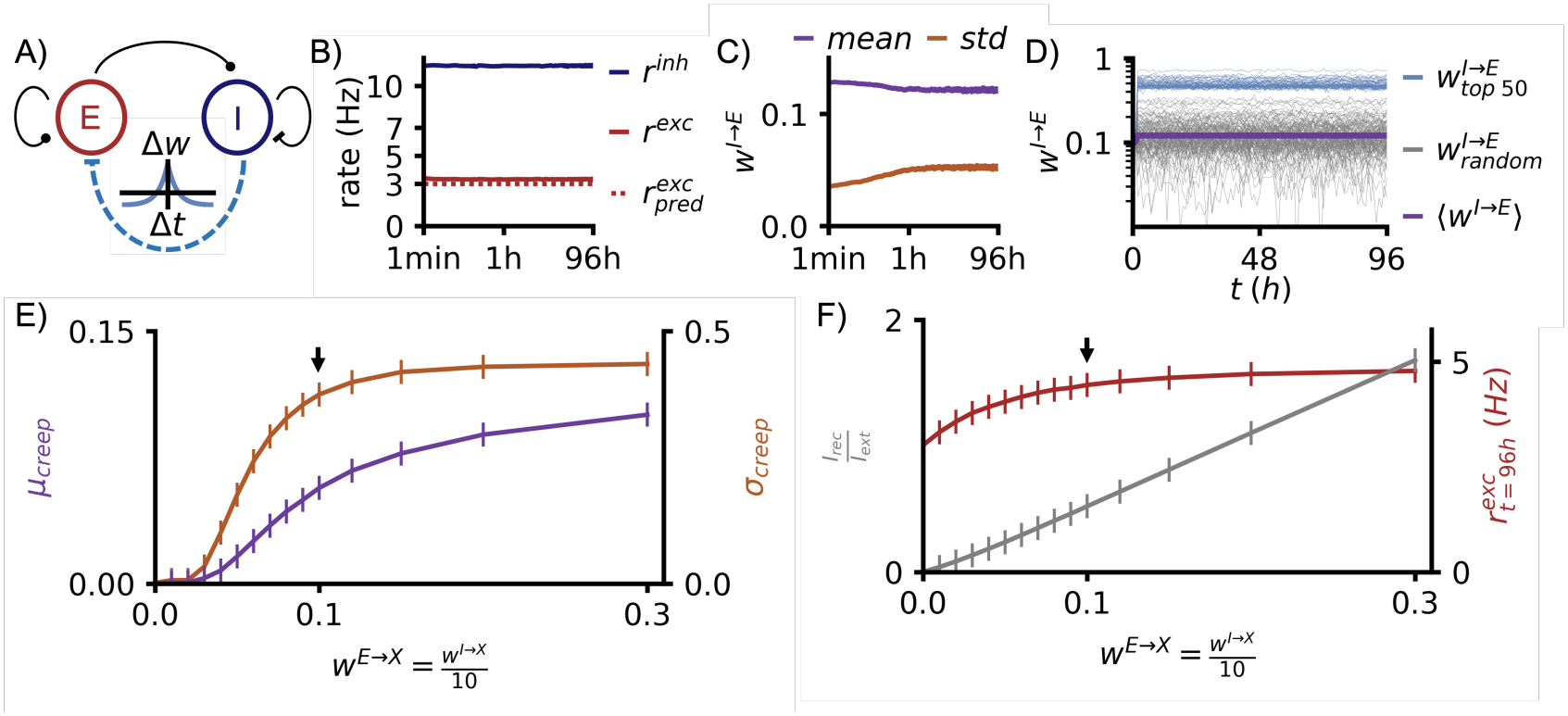
Weight creep under symmetric iSTDP vanishes in weak recurrent networks. **A**: “Weak recurrent” network. Recurrent spiking network similar to Fig. 1 with all recurrent weights scaled down 10x, simulated for 96 h. **B**: Population firing rate of the excitatory and inhibitory neurons (logarithmic x-axis). Dotted line: target rate for excitation predicted by mean-field analysis. **C**: Evolution of the mean and standard deviation of the I-to-E weights during the simulation (logarithmic x-axis). **D**: Evolution of individual I-to-E weights (logarithmic y-axis), either picked at random in grey or the top 50 weights in blue, mean in purple. **E**: Parameter sweep on the values of all recurrent weights (scaled by a common factor, all other parameters fixed). The x-axis gives the excitatory recurrent weights; the inhibitory ones are ten times larger. Two quantifications of weight creep (see Equ. 3), *µ*_creep_ (resp. *σ*_creep_) quantifies changes in the mean (resp. standard deviation) of the I-to-E weights between 24 h and 96 h of simulation. The arrow indicates parameter values used in Fig. 1. **F**: Same sweep as in E over recurrent strength. Ratio of recurrent to external excitation (grey) and firing rate of the excitatory population after 96 h (red).

Taken together, the findings from Fig. 2 and Fig. 3 suggest that one way to prevent the weight creep phenomenon would be to provide more inhibitory spikes to the high-firing excitatory neurons uncovered in Fig. 2. This can be done in several ways, which we compared with the reference network (Fig. 5A). Increasing the strength of the (static) E-to-I weights to elicit higher inhibitory firing rates reduced, but did not eliminate weight creep (Fig. 5B): the excitatory neurons that still received fewer than approx. 200 inhibitory spikes per second exhibited a similar amount of weight creep as the neurons receiving the same number of inhibitory spikes in the reference network. Alternatively, we doubled the number of connections in the network, while halving the strength of individual connections to avoid synchronous regular regimes^46,47^, so that all excitatory neurons would now receive more inhibitory spikes than in the reference case from Fig. 1. This strongly reduced weight creep, but did not fully eliminate it, as the standard deviation of the I-to-E weights still increased (Fig. 5C).

**Fig. 5.**
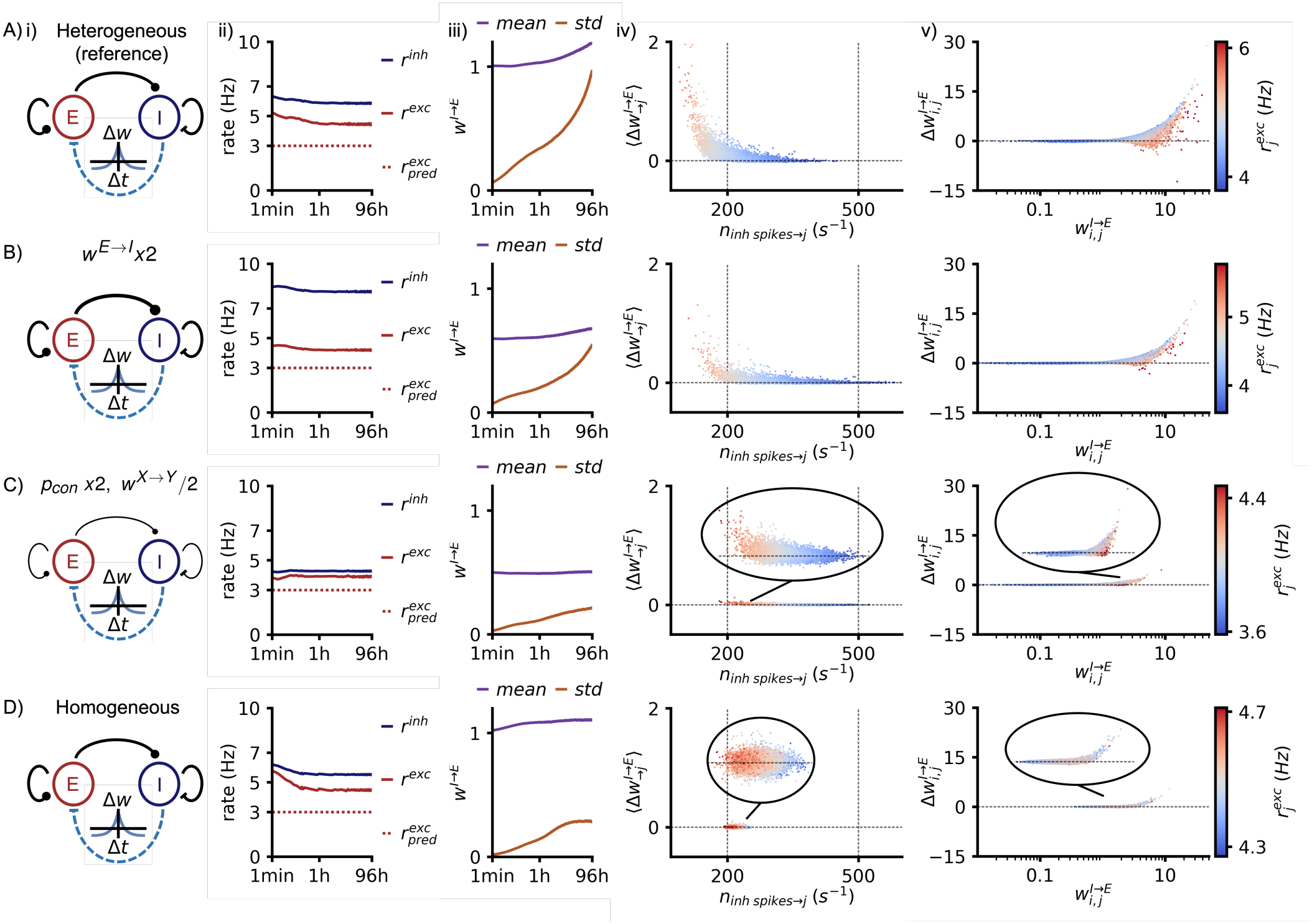
Additional inhibitory spikes reduce weight creep, which vanishes in a network with homogeneous in-degree. 96 h-simulations of four networks: **A**: reference network shown in Fig. 1. **B**: Network with (static) E-to-I weights doubled compared to reference. **C**: Network with probability of connection of all recurrent synapses doubled (4%), and all initial recurrent weights halved. **D**: Network with the same parameters and the same connection probability as the reference case, but in which every neuron received exactly *N*_pre_*ϵ* connections (“homogeneous” case), whereas in A–C the number of incoming connections varied from neuron to neuron. **i**: Schematic of each network. **ii**: Evolution of the firing rate of the excitatory and inhibitory populations (logarithmic x-axis). Dotted line: target rate for excitation predicted by mean-field analysis. **iii**: Evolution of the mean and standard deviation of the I-to-E weights (logarithmic x-axis). **iv**: Mean incoming weight change (*w*_*ij*_ (96*h*) *− w*_*ij*_ (24*h*)) of each excitatory neuron versus the number of inhibitory spikes it received per second, color-coded by its firing rate (color scale as in v). Vertical dashed lines mark 200 and 500 inhibitory spikes per second, for comparison across networks. **v**: Weight change of individual I-to-E synapses between 24 h and 96 h versus their weight after 96 h of simulation (logarithmic x-axis), color-coded by the firing rate of the postsynaptic (excitatory) neuron. Insets in iv and v (C, D): enlarged views. Note the different color scales across networks.

### Weight creep vanishes in a network with homogeneous in-degree

Surprisingly, the most effective way to eliminate weight creep was not to provide more inhibitory spikes, but to make the connectivity more homogeneous. The implementation of sparse connectivity in this work consisted in a binomial distribution B(*N*_pre_*N*_post_, *ϵ*) with *ϵ* the sparsity, in line with previous work^19,30,37^, so that the number of incoming connections varied from neuron to neuron (expected from the binomial distribution: 40 ± 6 inhibitory connections per excitatory neuron, mean ± standard deviation). Instead, we simulated a network for which each neuron received exactly *N*_pre_*ϵ* connections, which we refer to as the “homogeneous” case. The homogeneous and reference networks had the same connection probability, and thus the same average number of incoming and outgoing connections, as well as the same weights and external inputs. They therefore had the same first-order connectivity statistics and the same mean-field description, and differed only in the variability of the number of incoming connections across neurons. Both networks also reached similar population firing rates (Fig. 5A,D). Yet, the homogeneous network showed almost no weight creep over a four-day simulation (Fig. 5D). In this network, all excitatory neurons received a similar number of inhibitory spikes (approx. 190 to 260 per second), and their incoming synapses did not creep, whereas neurons receiving the same number of inhibitory spikes in the reference network still exhibited some weight creep (Fig. 5A,D). Thus, in our simulations, weight creep disappeared once the variability in the number of incoming connections across neurons was removed, a variability that the mean-field description ignores.

### Ineffective potentiation at strong synapses under the symmetric iSTDP rule

The findings above show that weight creep is localized at synapses to excitatory neurons receiving fewer inhibitory spikes compared to the other neurons in the network, and that, in the recurrent network, it occurred only with strong recurrent weights and variable in-degree. These neurons fire furthest above the target imposed by iSTDP, despite receiving disproportionately more total inhibition versus excitation than other neurons in the network. We thus investigated how spatiotemporal correlations could interact with the iSTDP rule to produce the observed weight creep.

The potentiation undergone by I-to-E synapses evolving with the symmetric iSTDP rule can be grouped into two categories when considering doublets of spikes (one presynaptic and one postsynaptic spike). The first category, “pre-post” LTP, is the potentiation triggered by a postsynaptic spike following a presynaptic spike (Fig. 6A, brown). Such potentiation can be considered to be “effective”, since under repeated presentation of the same doublet of spikes, the presynaptic spike would deliver more inhibition to the postsynaptic neuron, in time to potentially cancel the generation of the postsynaptic spike. The second category, “post-pre” LTP, is the potentiation triggered by a postsynaptic spike preceding a presynaptic spike (Fig. 6A, green). Such potentiation can be considered to be “ineffective”: under repeated presentation of the same doublet, the increased inhibition delivered by the potentiated inhibitory synapse would not influence the generation of the postsynaptic spike, as it precedes the presynaptic spike. Moreover, every presynaptic spike triggered LTD under the iSTDP rule. Note that for independent Poisson pre and postsynaptic spike trains (as assumed in mean-field theory), these two ways to trigger potentiation are equivalent^19^. When considering the weight updates that took place over the final hour of the reference network shown in Fig. 1, it appeared that the main form of potentiation undergone by synapses in the network after convergence of the activity dynamics was the post-pre potentiation (Fig. 6B). This effect was stronger for strong I-to-E synapses, which is expected, as strong inhibitory weights reduce the probability of a postsynaptic spike following a presynaptic spike, which corresponds to the pre-post potentiation, leaving only the post-pre potentiation to balance LTD. For the strongest 1% of the synapses, the post-pre potentiation alone amounted to approx. 90% of LTD, and the total potentiation exceeded LTD by approx. 7% (Fig. 6B).

**Fig. 6.**
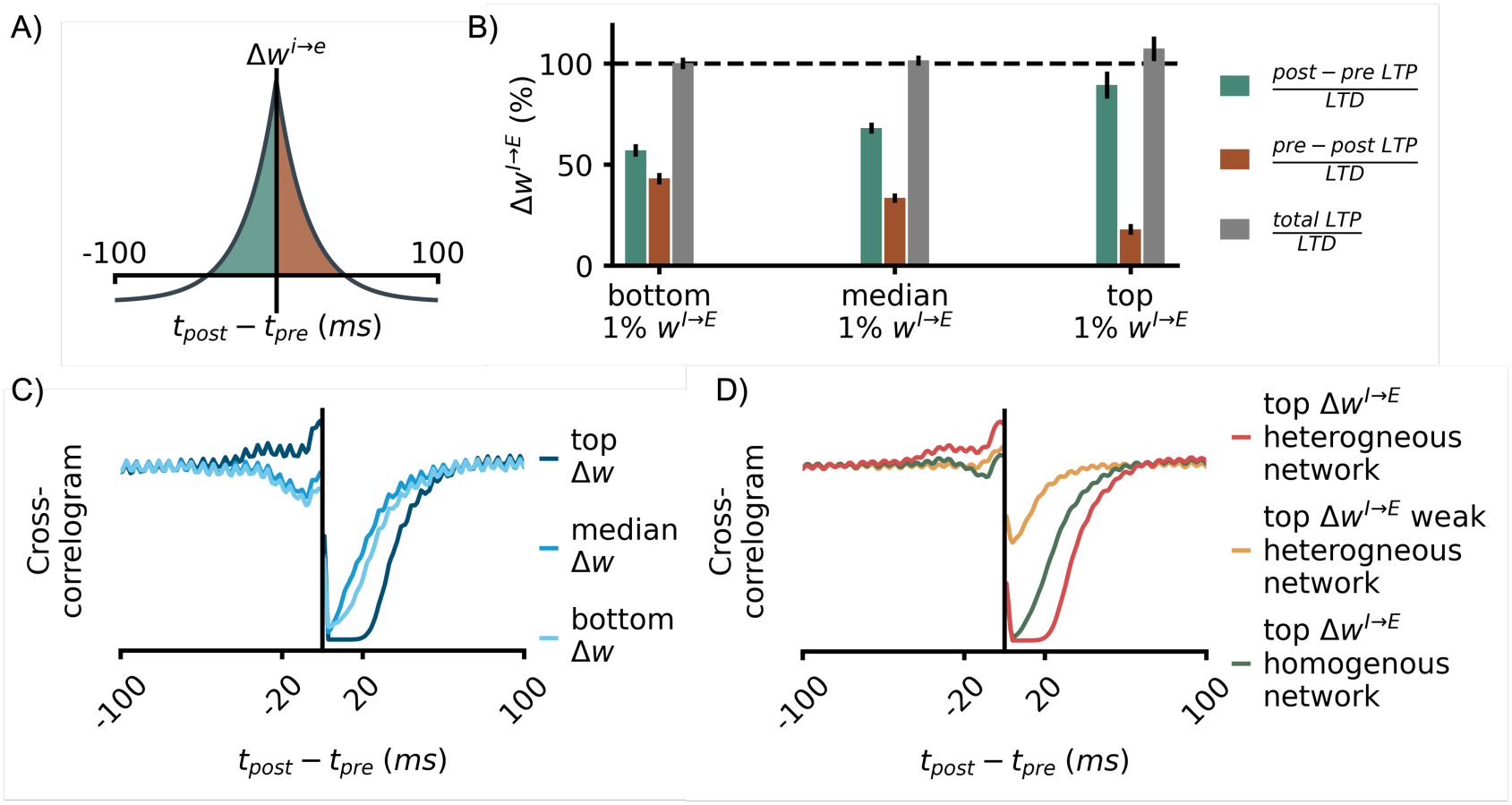
Fine-grained spike correlations and weight creep. **A**: Symmetric iSTDP rule from Vogels, Sprekeler et al.^19^: weight changes as a function of the time lag between one pre- and one postsynaptic spike. Doublets of spikes trigger potentiation if they are close enough together, whether a presynaptic spike follows (green, “post-pre” potentiation) or precedes (brown, “pre-post” potentiation) the postsynaptic spike. **B**: Cumulative weight changes that occurred at plastic synapses over the last hour of a 96-hour-simulation, classified as either arising from “pre-post” (brown) or “post-pre” (green) potentiation, and their sum (grey), for the weakest 1%, the median 1% and the strongest 1% of the I-to-E weights. The results are normalized by the amount of LTD the synapse has undergone during that same time period and expressed as percentages; the dashed line marks equal potentiation and depression. **C**: Post-spike triggered average pre-spike histogram (PSTAPSH): cross-correlogram between connected pairs of inhibitory and excitatory neurons^48^. For every postsynaptic spike of a given synapse, all presynaptic spikes within a second of the postsynaptic spike are collected, and presented as a normalized histogram (lags within 100 ms shown; negative lags correspond to post-pre pairs). PSTAPSH for 3 groups of synapses in the reference network: the 500 weights undergoing the largest, median, and lowest amount of weight creep during the simulation. **D**: PSTAPSH of the 500 weights undergoing the most creep in 3 simulations: reference (Fig. 1, “heterogeneous” in the legend), weak recurrent (Fig. 4, “weak heterogeneous”) and homogeneous (Fig. 5D) networks.

We hypothesized that an overabundance of the post-pre doublets of spikes arising from spatiotemporal correlations could lead to the observed creep of the I-to-E weights without actually bringing down the firing of the postsynaptic excitatory neurons considered. We computed cross-correlations of spike train pairs between connected presynaptic (inhibitory) and postsynaptic (excitatory) neurons. At every postsynaptic spike, we gathered all the presynaptic spikes within 1 s of the postsynaptic spike and computed the lags between the spike times (the full 1 s window is shown in Supp. Fig. 6A,B). This analysis was performed over the final 20 min of the 4-day simulation of the reference network, for various groups of I-to-E synapses. We first compared the average cross-correlograms for the 500 strongest, median, and weakest I-to-E synapses in the reference network (Supp. Fig. 6C). As expected, the stronger the inhibitory weight, the less likely a postsynaptic spike followed a presynaptic spike. The strong synapses were experiencing comparatively more post-then-pre events than weaker synapses. When grouping synapses based on the amount of weight creep they experienced, the synapses with the largest amount of weight creep in the network underwent more post-then-pre events than the others (Fig. 6C). Overall, these plots reveal that some synapses underwent many post-then-pre events, within the potentiation window of the iSTDP rule (20 ms). As a result, these synapses could sustain weights so high that no pre-then-post events could take place (Fig. 6C; Supp. Fig. 6C). This explains how inhibitory weights onto some neurons can increase without lowering the postsynaptic firing rate: the potentiation they receive comes mostly from post-pre pairs. Surprisingly, when grouping synapses by the firing rate of their postsynaptic (excitatory) neurons, no clear difference in the frequency of post-then-pre events within 20 ms could be seen, showing that not all the incoming weights to the high firing excitatory neurons were subject to weight creep (Supp. Fig. 6D; see also Fig. 2E).

Finally, we compared cross-correlograms of the 500 weights undergoing the most weight creep in 3 networks: the reference case from Fig. 1 (labeled “heterogeneous” in the figure), the weak recurrent network shown in Fig. 4 (“weak heterogeneous”) and the homogeneous network from Fig. 5D. Note that only the first network exhibited some weight creep, although the second had the same variability in the number of incoming connections, and the third the same weights and first-order connectivity statistics. The cross-correlograms revealed that the synapses in the reference network underwent proportionally more post-then-pre events within the post-pre potentiation window of iSTDP than synapses in the other two networks, and that this excess was absent in the homogeneous network (Fig. 6D; Supp. Fig. 6B).

### Classical measures of spatiotemporal correlations do not predict weight creep

We investigated whether classical metrics to detect spatiotemporal correlations in recurrent spiking networks would be able to reveal the fine-grained spike correlations shown by the cross-correlograms. The coefficient of variation of the inter-spike intervals, *cv*(*ISI*), is a widely used metric to detect regularity in individual spike trains^30,31^. However, neither the value of the *cv*(*ISI*) of the presynaptic (inhibitory) neuron nor of the postsynaptic (excitatory) neuron of an I-to-E synapse in the reference network appeared to be correlated with the amount of weight creep measured at that synapse (Supp. Fig. 7A–C).

At the population level, statistics of the evolution of the population firing rate across time can be used to measure synchrony in the network dynamics^30,31^. However, the Fourier spectrum of the population firing rate computed over successive 1 ms windows did not reveal major differences between the reference network exhibiting creep and the homogeneous network from Fig. 5D, which did not, whereas it differed in the weak recurrent network from Fig. 4 (Supp. Fig. 7D,E). We went back to the sweep over recurrent strengths performed in Fig. 4E,F and computed the Pearson correlation coefficient between the excitatory and inhibitory population rate (Supp. Fig. 7F), as well as the mean *cv*(*ISI*) of the excitatory neurons and the standard deviation of the population firing rate (Supp. Fig. 7G). Although weight creep increased together with these three metrics across the sweep, the homogeneous network from Fig. 5D had values of these metrics similar to those of the reference network (Supp. Fig. 7F,G, black star), but no weight creep. Whether or not a network simulated with iSTDP would experience weight creep could thus not be predicted by these widely used indicators of spatiotemporal correlations. Overall, classical indicators of spatiotemporal correlations failed to predict whether a network would exhibit weight creep, as they did not distinguish the homogeneous network from the reference network.

### Modifying the iSTDP rule to prevent weight creep

Having identified where weight creep arises in plastic networks evolving with the iSTDP rule proposed by Vogels, Sprekeler et al.^19^, we propose different strategies to prevent this phenomenon. A first possibility is to remove or reduce the spike correlations, either by lowering the recurrent weights or making the network feedforward (Figs. 3, 4). Another way is to make the in-degree homogeneous (Fig. 5D). However, given the wealth of spike-correlations observed in the brain^36,49^ and the heterogeneity of connectivity data^33–35^, a more realistic solution would be to adapt the plasticity rule so that it is able to elicit stable weight dynamics even in the face of heterogeneous connectivity and of fine-grained correlations between excitatory and inhibitory spike trains.

Given the analysis carried out in Fig. 6, a natural solution would be to remove entirely the post-pre potentiation in the iSTDP rule (*κ* = 0; Fig. 6A) and adjust the other parameters of the rule so that the target activity predicted by mean-field theory (Equ. 2) remains unchanged. The resulting asymmetric rule (Fig. 7A), embedded in the same network as in Fig. 1, still constrained excitatory activity (Fig. 7B,C), with irregular and asynchronous spiking (Fig. 7D,E), but at a higher population rate (approx. 6 Hz instead of 4.5 Hz). This rule largely removed weight creep (Fig. 7F–I). Interestingly, the peak of sub 20 ms post-then-pre events was largely gone from the cross-correlograms (Fig. 7J). Weight creep was largely absent for all excitatory neurons, including those receiving few inhibitory spikes, although single-neuron rates reached approx. 13 Hz, compared with 6 Hz under the symmetric rule (Figs. 2, 7K,L). This higher rate is expected, as all the potentiation now relies on pre-post pairs, which inhibition itself makes rarer (see Methods).

**Fig. 7.**
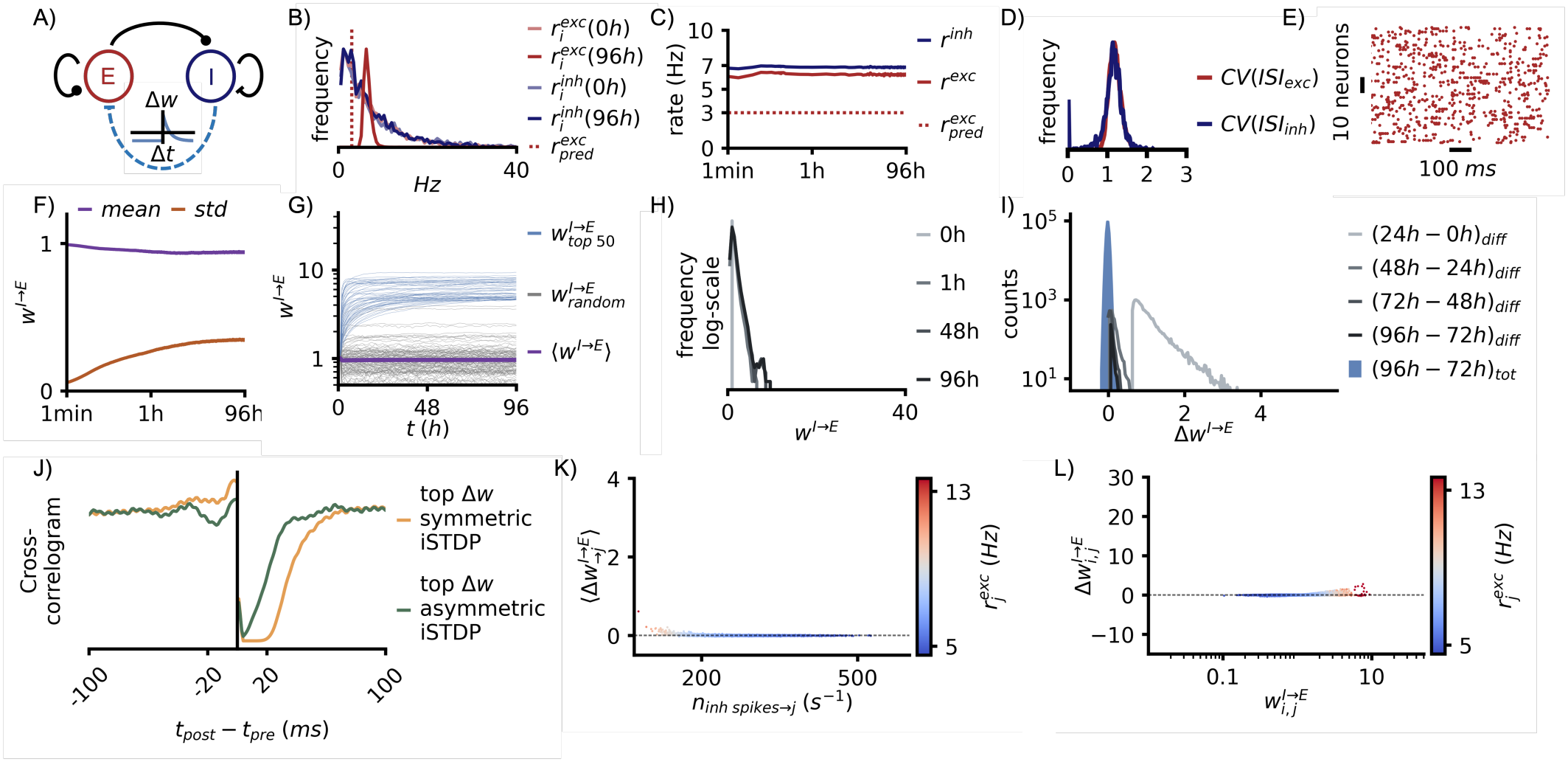
An asymmetric iSTDP rule alleviates weight creep. **A**: Recurrent spiking network simulated for four days with an asymmetric inhibitory plasticity rule at the I-to-E synapses (dashed line), in which the post-pre potentiation is removed. **B**: Distribution of the firing rate of excitatory and inhibitory neurons over the first 10 s and the final 10 s of simulation. Dotted line: target rate for excitation, as in C. **C**: Firing rate of the excitatory and inhibitory populations (logarithmic x-axis), and target rate for excitation predicted by mean-field analysis (dotted line). **D**: Distribution of the coefficient of variation of the inter-spike intervals (cv(ISI)) of excitatory and inhibitory neurons at the end of the simulation. **E**: Raster plot of 100 random excitatory neurons over the final second of simulation. **F**: Evolution of the mean and standard deviation of the I-to-E weights during the simulation (logarithmic x-axis). **G**: Evolution of individual I-to-E weights (logarithmic y-axis), either picked at random in grey or the top 50 weights in blue. Purple: mean of all I-to-E weights. **H**: Evolution of the weight distribution of the I-to-E connectivity (logarithmic y-axis). **I**: Blue: distribution of I-to-E weight changes over the last 24 h of simulation (logarithmic y-axis). Shades of grey: difference between the positive and negative parts of the distribution of I-to-E weight changes (as in Fig. 1I), computed for each day of the simulation. **J**: PSTAPSH of the 500 weights undergoing the most creep in the reference simulation shown in Fig. 1 (symmetric iSTDP) and in the asymmetric case. **K**: Mean incoming weight change (*w*_*ij*_ (96*h*) *− w*_*ij*_ (24*h*)) of each excitatory neuron as a function of the number of inhibitory spikes it received per second, color-coded by its firing rate. **L**: Weight change of individual I-to-E synapses between 24 h and 96 h as a function of their weight after 96 h of simulation (logarithmic x-axis), color-coded by the firing rate of the postsynaptic (excitatory) neuron. Axis ranges as in Figs. 1 and 2, except for the x-axis in K; note the different color scale.

## II. Discussion

The symmetric iSTDP rule of Vogels, Sprekeler, et al.^19^ did not bring inhibitory weights to a steady state in strongly coupled recurrent networks with heterogeneous in-degree. A subset of I-to-E weights kept growing for at least eight days while firing rates stayed constant (Fig. 1, Supp. Fig. 1). At strong inhibitory synapses a postsynaptic spike rarely follows a presynaptic one, so at the strongest 1% of synapses post-before-pre pairs supplied about 85% of the potentiation (Fig. 6B). This potentiation cannot lower the postsynaptic rate. It amounted to about 90% of depression, and total potentiation to about 107%. Creep was absent with weak recurrence and with homogeneous in-degree (Figs. 4, 5D), and in a feedforward network it appeared only when the postsynaptic neuron received fewer than approx. 5 inhibitory inputs (Fig. 3). It was reduced but not abolished by additional inhibitory spikes (Fig. 5B,C). Removing post-before-pre potentiation largely stopped the growth (Fig. 7F,G), but excitatory neurons then fired at higher and more broadly distributed rates (approx. 6 Hz instead of 4.5 Hz; Figs. 1C, 7B,C).

The reference and the homogeneous networks had the same connection probability, the same weights and the same external inputs, and thus the same mean connectivity and the same mean-field description. They also reached similar population firing rates (Fig. 5A,D) and could not be told apart by classical measures of spatiotemporal correlations (Supp. Fig. 7). Yet only the network in which the number of incoming connections varied from neuron to neuron exhibited weight creep, although this variability was modest. Both ways of drawing sparse connectivity are in use^11,19,37^, the choice is often left ambiguous in model descriptions^38^, and it is known to shape network activity^38,39^. Our results show that it can also decide whether a plasticity rule reaches a steady state. We therefore suggest that studies of plasticity in recurrent networks report how the number of incoming connections is distributed, and test the stability of plasticity rules with variable in-degree. A homogeneous in-degree is not a remedy, as input connectivity in cortex is substantially heterogeneous^33^.

For independent Poisson spike trains the two potentiation windows are equivalent^19^, so mean-field theory cannot distinguish the symmetric from the asymmetric rule. In recurrent networks, excitation and inhibition are correlated^36^, such correlations arise from the recurrent dynamics itself^50,51^, and heterogeneous connectivity broadens the distribution of pairwise covariances^40^. The *cv*(*ISI*), population-rate spectra and the correlation between excitatory and inhibitory population rates did not predict creep (Supp. Fig. 7); cross-correlograms at the plastic synapses differed between networks with and without creep (Fig. 6C,D). Festa et al.^44^ showed that a reciprocal E-to-I connection produces post-before-pre pairs that a symmetric iSTDP kernel potentiates, and they classed the rule studied here as rate-dominated, with only slow residual changes in connectivity once the rate target is reached^52^. In their networks the plastic I-to-E connections were all-to-all, so every excitatory neuron had the same inhibitory in-degree. Our results show that, in a large network with variable in-degree, the same rule fails to reach a weight steady state at strong synapses over days. Weight changes under STDP separate into a rate term and a spike-correlation term^53^. For independent spike trains, post-before-pre potentiation at a synapse equals depression times the postsynaptic rate divided by 6 Hz, which already accounts for most of the potentiation we measured (Fig. 6B); how much spike correlations add remains to be quantified. We did not test whether creeping synapses are enriched for reciprocal E-to-I connections. A related effect exists at excitatory synapses, where acausal STDP picks up lag-symmetric correlations from shared inputs and causal STDP does not^54^, and where symmetric kernels favor bidirectional connections and asymmetric Hebbian kernels unidirectional ones^45^.

We did not test other plasticity rules. Weight-dependent updates^43^ would bound the growth without removing the ineffective potentiation. Co-dependent inhibitory plasticity^11^, a second inhibitory population following a different rule^28^, or plasticity at E-to-I or I-to-I synapses that raises inhibitory drive where it is lacking, are further candidates.

Both symmetric^24,25^ and asymmetric^26^ inhibitory STDP have been observed. In mouse orbitofrontal cortex, PV-to-pyramidal synapses were reported to follow a symmetric rule and SOM-to-pyramidal synapses an asymmetric one^27^. To the best of our knowledge, there is no evidence that symmetric rules are confined to feedforward pathways; in the one study that compared both within a recurrent circuit, the rule differed by interneuron type^27^. Our results suggest that creep occurred with sparse and uneven inhibitory input and vanished when in-degree was uniform (Fig. 5C,D). PV interneurons contact nearby pyramidal cells densely and unspecifically^55^, which is close to the regime in which the symmetric rule did not creep. We therefore predict that symmetric windows occur where inhibitory input onto each cell is dense and uniform, and that synapses with sparse or uneven input follow asymmetric rules or are bounded by a mechanism not included here.

One could speculate that sustained growth of an inhibitory synapse could act as a local signal for structural plasticity, recruiting additional inhibitory inputs onto the affected neuron.

Finally, it should be noted here that our observation is a theoretical wrinkle of a plasticity rule studied in isolation, far from its natural habitat. In the biological brain, STDP, and more generally a plasticity rule of any kind, is unlikely to be an isolated mechanism^11^, and we may well be missing important links to other physiological domains of neural housekeeping such as but not limited to cellular metabolism^56^.

## III. Methods

### Neuron model

All neurons were modeled as conductance-based leaky integrate-and-fire neurons with AMPA and GABA conductances, as in the original study^19^. The membrane potential dynamics of a neuron *i* followed:

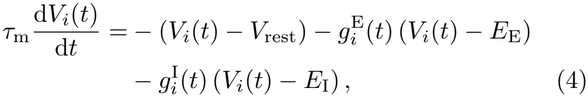

with the excitatory (“AMPA”) and inhibitory (“GABA”) conductances 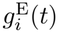 and 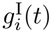 for excitatory and inhibitory synapses, respectively, expressed in units of the leak conductance. A postsynaptic spike was emitted whenever the membrane potential *V*_*i*_(*t*) crossed a threshold *V*_th_ from below, with an instantaneous reset to *V*_reset_. The membrane potential was clamped at *V*_reset_ for the duration of the refractory period, *τ*_ref_, after the spike. Conductances changed according to

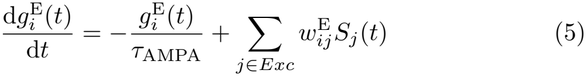

and

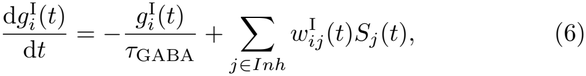

where *τ*_m_ = 20 ms, *V*_rest_ = −60 mV, *V*_reset_ = −60 mV, *V*_th_ = −50 mV, *τ*_ref_ = 5 ms, *E*_E_ = 0 mV, *E*_I_ = −80 mV, *τ*_AMPA_ = 5 ms, and *τ*_GABA_ = 10 ms were taken from previous work^19^, and *S*_*k*_(*t*) = ∑ *δ*(*t* − *t*^∗^_*k*_) the spike train of presynaptic neuron *k*, with *t*^∗^_*k*_ being the spike times of neuron *k*, and *δ* the Dirac delta symbol.

### Network simulations

Recurrent simulations were carried out using a randomly connected network of conductance-based leaky-integrate and fire neurons (sparsity 2%), composed of 8000 excitatory neurons and 2000 inhibitory neurons. All neurons received inputs from 5000 Poisson neurons with 2% sparsity, at 7 Hz with weight 0.1. All throughout this study, weights are expressed in units of leak conductance.

A full description of the parameter values, largely taken from^19^, can be found in the Supplementary material (Tables I–III). In particular, the values for all other static recurrent weights corresponded to EPSPs on the order of a millivolt.

**Table I.** Neuron model parameters. Shared by excitatory and inhibitory neurons.

| Neuron model parameters (E and I populations) |  |  |
|---|---|---|
| Membrane time-constant | *τ<sub>m</sub>* | 20ms |
| Resting potential | *V*<sub>rest</sub> | −60mV |
| Excitatory reversal potential | *E*<sub>E</sub> | 0mV |
| Inhibitory reversal potential | *E*<sub>I</sub> | −80mV |
| GABA time-constant | *τ*<sub>GABA</sub> | 10ms |
| AMPA time-constant | *τ*<sub>AMPA</sub> | 5ms |
| Threshold | *V*<sup>th</sup> | −50mV |

**Table II.** Network parameters. Recurrent and input connectivity of the reference network (Fig. 1). Weights in units of *g*_leak_.

| Network parameters |  |  |
|---|---|---|
| Number of excitatory neurons | *N*<sub>E</sub> | 8000 |
| Number of inhibitory neurons | *N*<sub>I</sub> | 2000 |
| Initial EE weights | *w*<sub>EE</sub> | 0.1 |
| Initial EI weights | *w*<sub>EI</sub> | 0.1 |
| Initial IE weights | *w*<sub>IE</sub> | 1 |
| Initial II weights | *w*<sub>II</sub> | 1 |
| Sparsity (EE, EI, IE, II) | *ξ*<sub>rec</sub> | 0.02 |
| Number of input neurons | *N*<sub>ext</sub> | 5000 |
| Sparsity inputs (Ext-E, Ext-I) | *ξ*<sub>ext</sub> | 0.02 |
| Input weights (Ext-E, Ext-I) | *w*<sub>ext</sub> | 0.1 |

**Table III.** Plasticity parameters. Symmetric iSTDP rule (Eq. 1) at I-to-E synapses.

| Plasticity parameters |  |  |
|---|---|---|
| LTD on presynaptic spike | *α* | 0.12 |
| Hebbian potentiation | *γ*, *κ* | 1 |
| Learning rate | *η* | 0.001 |

The code for simulations and analysis of this paper is available on GitHub (https://github.com/VogelsLab/IEcreep). Simulations were performed using the Auryn simulator^37^, using Euler numerical integration with a timestep of 0.1 ms. All network simulations used the same random seed, so each condition is a single realization. In a single-neuron test, Euler integration at this timestep became inaccurate only for inhibitory weights above approx. 200, well above the weights reached here (Supp. Fig. 4).

### Plasticity and mean-field theory

Only the I-to-E weights were plastic in the network, following the plasticity rule used in Vogels, Sprekeler et al.^19^:

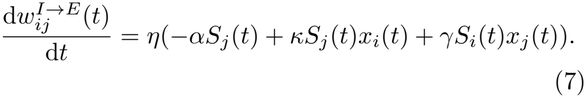

The variables *x*_*j*_(*t*) and *x*_*i*_(*t*) account for the trace of spike trains of pre- and postsynaptic spikes:

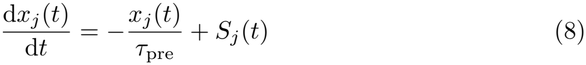

and

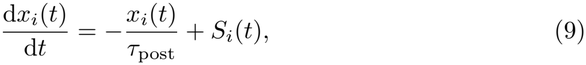

where *τ*_pre_ and *τ*_post_ are the time constants of the traces associated to the pre- and postsynaptic neurons, respectively.

Unless mentioned otherwise, *τ*_pre_ = *τ*_post_ = *τ*_stdp_ = 20 *ms*. Note that this equation is the same as Equ. 1, repeated for clarity.

Below we detail the analysis carried out previously^19^. Assuming the existence of a steady state on the activity and weight dynamics, this steady state verifies:

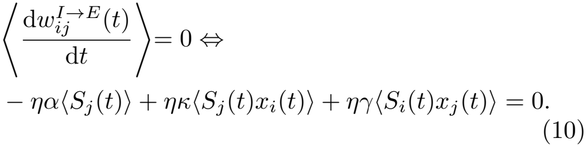

In^19^, the pre- and postsynaptic spike trains are assumed to be independent, thus follows ⟨*S*_*j*_(*t*)*x*_*i*_(*t*)⟩ = ⟨*S*_*j*_(*t*)⟩⟨*x*_*i*_(*t*)⟩ = *r*_*j*_*τ*_stdp_*r*_*i*_, with *r*_*k*_ the firing rate of neuron k, and ⟨*S*_*i*_(*t*)*x*_*j*_(*t*)⟩ = ⟨*S*_*i*_(*t*)⟩ ⟨*x*_*j*_(*t*)⟩ = *r*_*i*_*τ*_stdp_*r*_*j*_. This leads to a theoretical target firing rate for excitatory neurons^19^, which is Equ. 2 with *τ*_pre_ = *τ*_post_ = *τ*_stdp_:

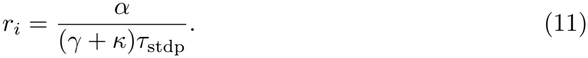

In simulations, excitatory neurons settled above this prediction (approx. 4.5 Hz instead of 3 Hz, Fig. 1C). A likely reason is that the independence assumption fails at inhibitory synapses: each presynaptic spike makes a postsynaptic spike less likely for a time on the order of *τ*_GABA_, so pre-before-post pairs are rarer than assumed and the theory overestimates potentiation. The same offset appears in the feedforward simulation, which has no recurrent correlations (Fig. 3B).

### Feedforward simulations

To reproduce as best as possible the excitatory and inhibitory inputs to an excitatory neuron as in the recurrent case, a single conductance-based leaky-integrate-and-fire neuron received excitatory inputs from 160 excitatory Poisson neurons spiking at 5 Hz with weight 0.1 (2% sparsity from 8000 neurons, Fig. 1C), 40 inhibitory neurons spiking at 6 to 7 Hz with weight 1 (2% sparsity from 2000 neurons), as well as 100 excitatory connections from Poisson neurons at 7 Hz (2% sparsity from 5000 input neurons) with weight 0.1. The I-to-E weights were plastic according to the iSTDP rule (Equ. 1).

### Simulation analysis

*Population firing rates* were computed by averaging the number of spikes over all neurons from one population over consecutive temporal windows (10 minutes for analysis over the 4 days, and 1 ms for the computation of correlations).

*The mean and standard deviation of the I-to-E weights* were computed on the full connectivity matrix at every hour of simulation. When a higher temporal resolution was needed, the value of 100 random I-to-E weights was also recorded every second.

*Total excitation and total inhibition:* the total excitation (resp. inhibition) onto a given neuron was computed by multiplying the average firing rate of every excitatory (resp. inhibitory) presynaptic partner and their weight onto the neuron considered, summed over each presynaptic partner.

*Cross-correlation plots:* for each pre- and postsynaptic neuron pair from a given group of I-to-E synapses, at each postsynaptic spike, the lags to all presynaptic spikes within 1 s of the postsynaptic spike were gathered, to compute a histogram of lags for each synapse, normalizing both for the post- and presynaptic firing rates. The lag distribution was finally averaged over synapses from the group. We also performed a similar analysis for which we only considered the closest preceding and following spikes of the presynaptic spike train to a given postsynaptic spike. The resulting plots, though reminiscent of the pairwise potentiation protocols widely used in the literature^4,25,57,58^, lead to a dependency on the presynaptic firing rate since neuron pairs with higher presynaptic firing rates will have smaller lags (Supp. Fig. 8).

## Acknowledgments

We would like to thank Poornima Ramesh, Nico Condruz, Douglas F. Tomé, and Maayan Levy for helpful discussions.

## Author contributions

BC and CC conceived the study. BC and EJA developed and implemented the computational models and performed the simulations and mean field analysis. BC, EJA, CC, and TPV contributed to the analysis and interpretation of the results. BC produced the figures. All authors wrote and edited the manuscript; they have read and approved the final manuscript. TPV supervised the project.

## Code availability

All code for running the simulations and reproducing the analysis is available on GitHub: https://github.com/ VogelsLab/IEcreep.

## Supplementary figures

**Supp Fig. 1.**
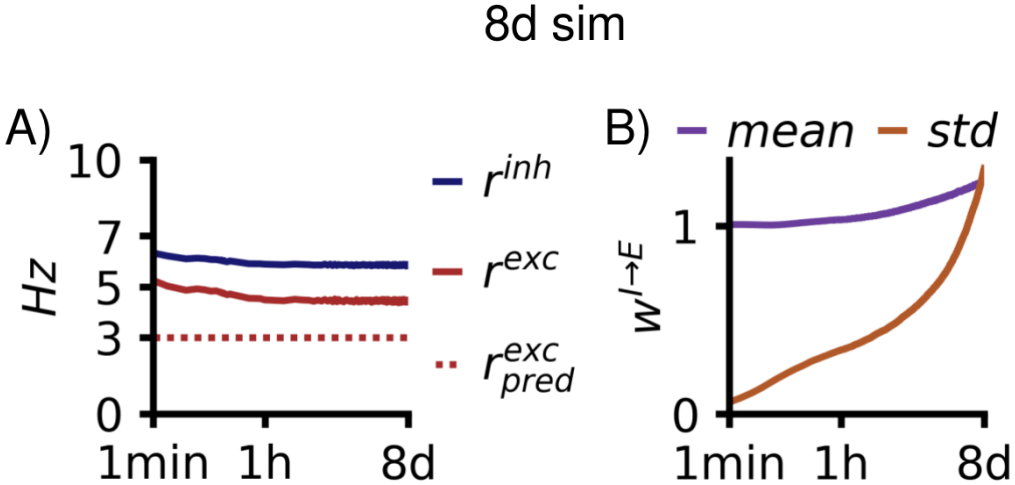
Reference simulation over 8 days. The network described in Fig. 1 is simulated for 4 more days. **A**: Evolution of the population firing rates (dotted line: target rate for excitation predicted by mean-field analysis). **B**: Evolution of the mean and standard deviation of the I-to-E weights. Logarithmic x-axes.

**Supp Fig. 2.**
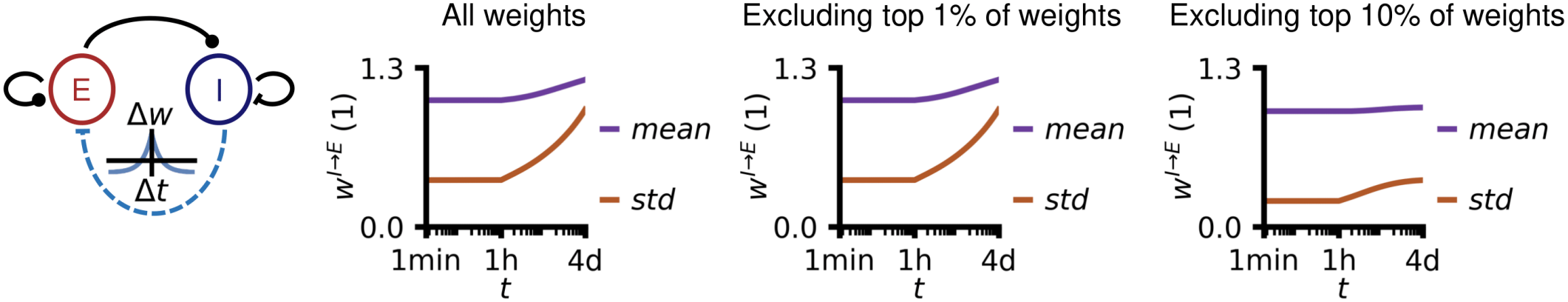
Weight creep is carried by the strongest weights. In the network described in Fig. 1, evolution of the mean and standard deviation of the I-to-E weights when excluding the 1% or 10% highest weights from the computation (logarithmic x-axis). These statistics were computed every hour, so the curves are flat before 1 h.

**Supp Fig. 3.**
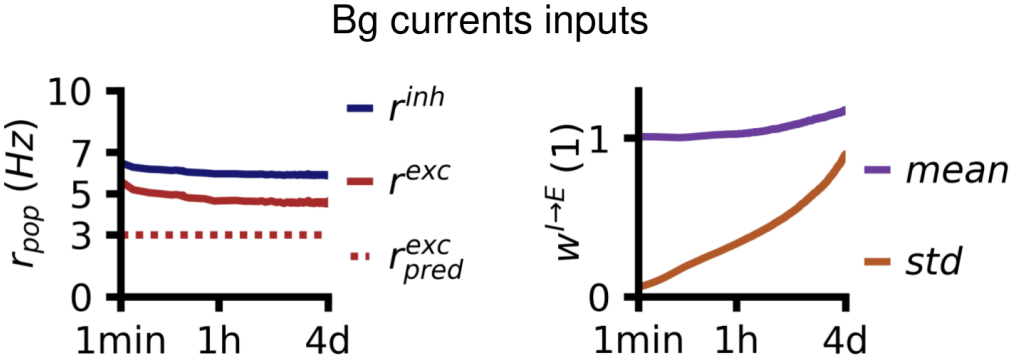
Network with background current inputs. The network described in Fig. 1 is simulated for 4 days but instead of receiving sparse Poisson inputs from a common pool of input neurons, each neuron receives a 200pA input current. Left: evolution of the population firing rates (dotted line: target rate for excitation predicted by mean-field analysis). Right: evolution of the mean and standard deviation of the I-to-E weights. Logarithmic x-axes.

**Supp Fig. 4.**
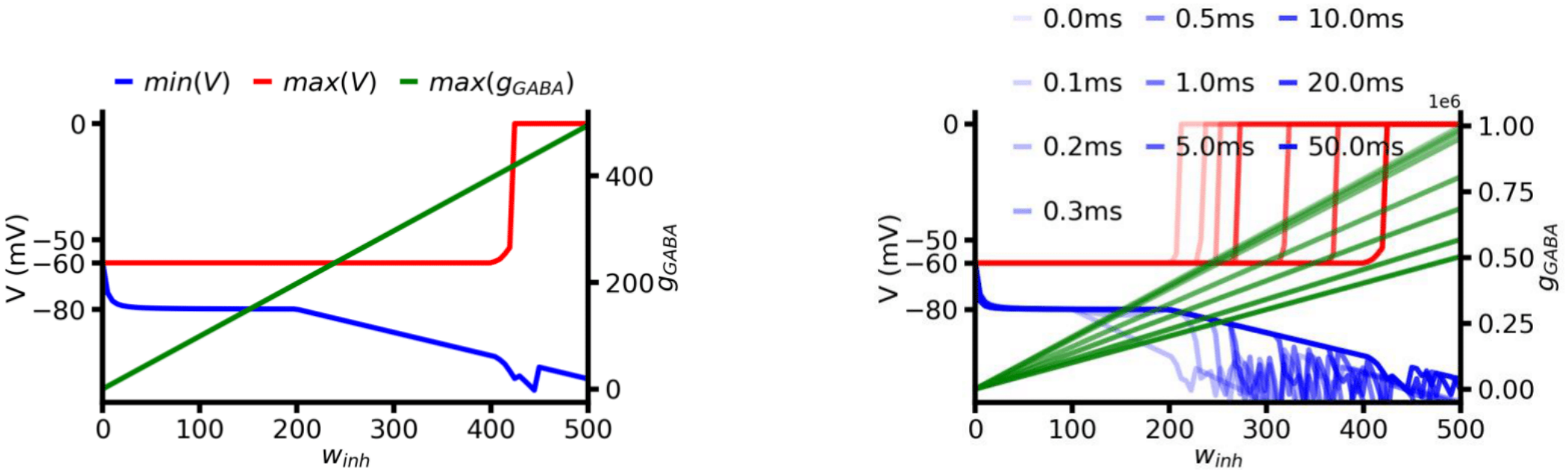
Numerical instabilities with Euler integration method due to high inhibitory weights appear at much higher weights than in this study. Left: single neuron receiving one inhibitory spike of weight *w*_*inh*_: minimum (blue) and maximum (red) of the membrane potential, and maximum inhibitory conductance (green). The membrane potential falls below the inhibitory reversal potential (*−*80mV) only for weights above approx. 200. Right: same for two inhibitory spikes separated by the interval given in the legend.

**Supp Fig. 5.**
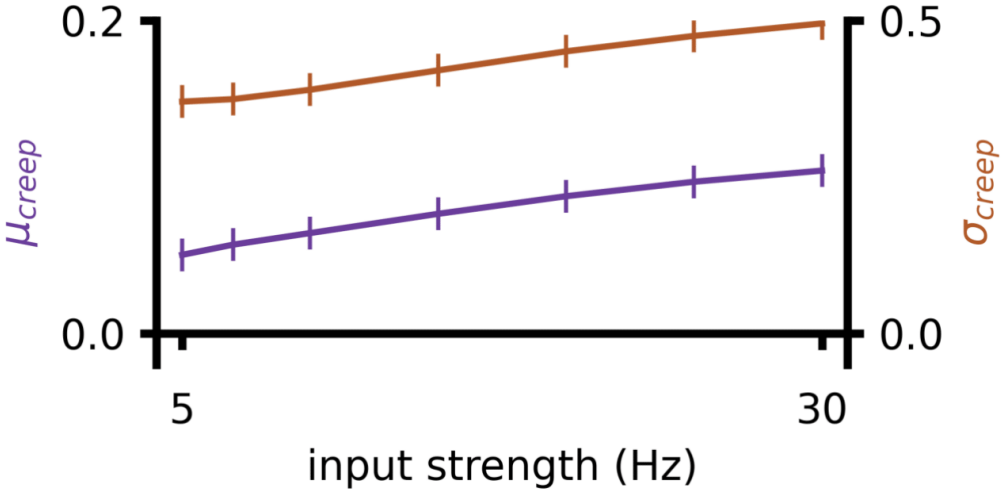
Sweep of input strength. The network described in Fig. 1 is simulated for 4 days with various input strengths, quantified as the firing rate of the Poisson inputs to both populations of the network (7 Hz in the reference network). The two quantifications of weight creep, *µ*_creep_ (purple) and *σ*_creep_ (orange), are shown (see Equ. 3).

**Supp Fig. 6.**
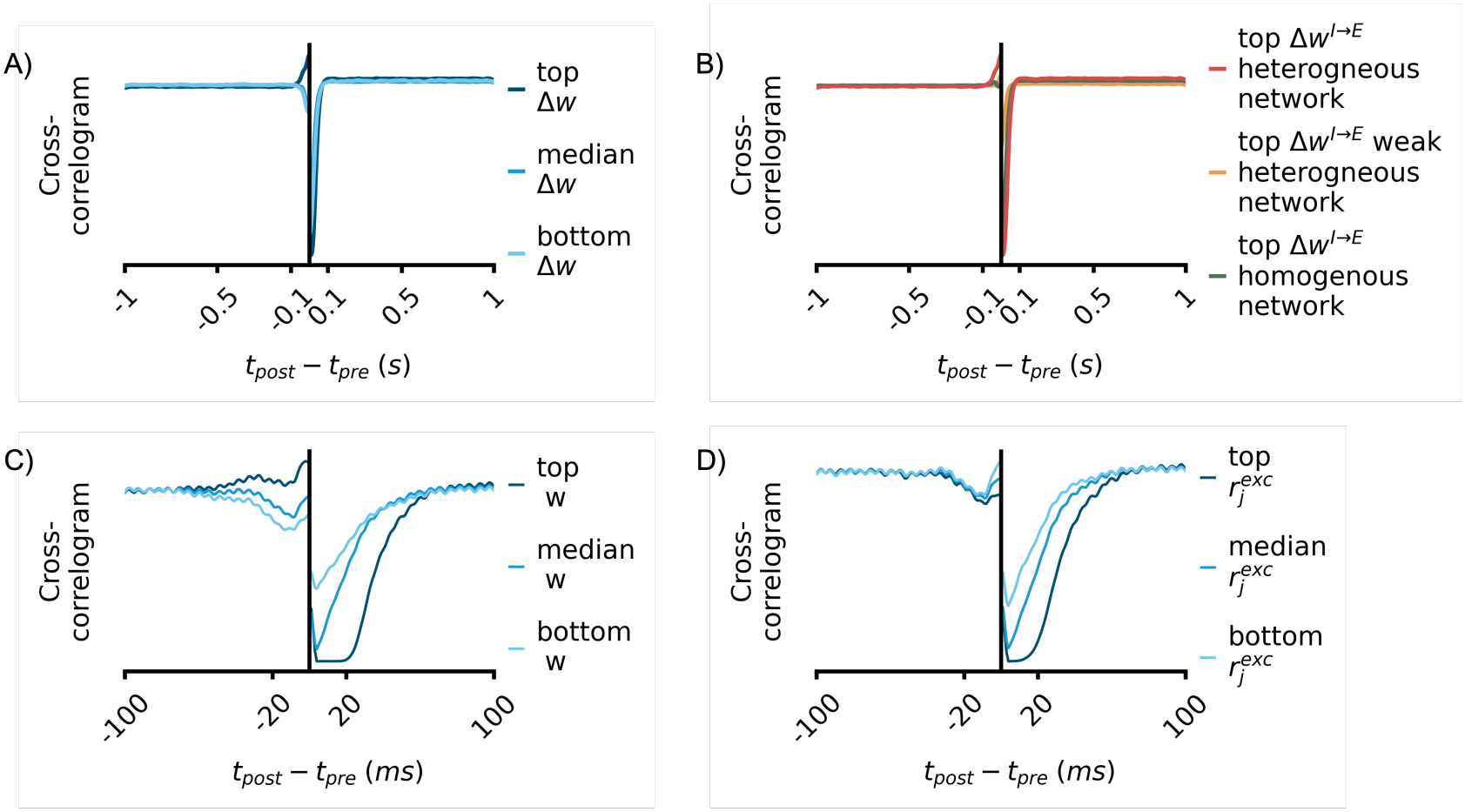
Fine-grained spike correlations and weight creep. Companion figure to Fig. 6. **A**: Same plot (PSTAPSH) as Fig. 6C but over the full 1 s over which the histogram is computed. **B**: Same plot (PSTAPSH) as Fig. 6D but over the full 1 s over which the histogram is computed. **C**: PSTAPSH of the 500 strongest, median and weakest weights after 96 h for the network shown in Fig. 1. **D**: PSTAPSH of the incoming weights onto the 50 excitatory neurons with the highest, median and lowest firing rates after 96 h for the network shown in Fig. 1.

**Supp Fig. 7.**
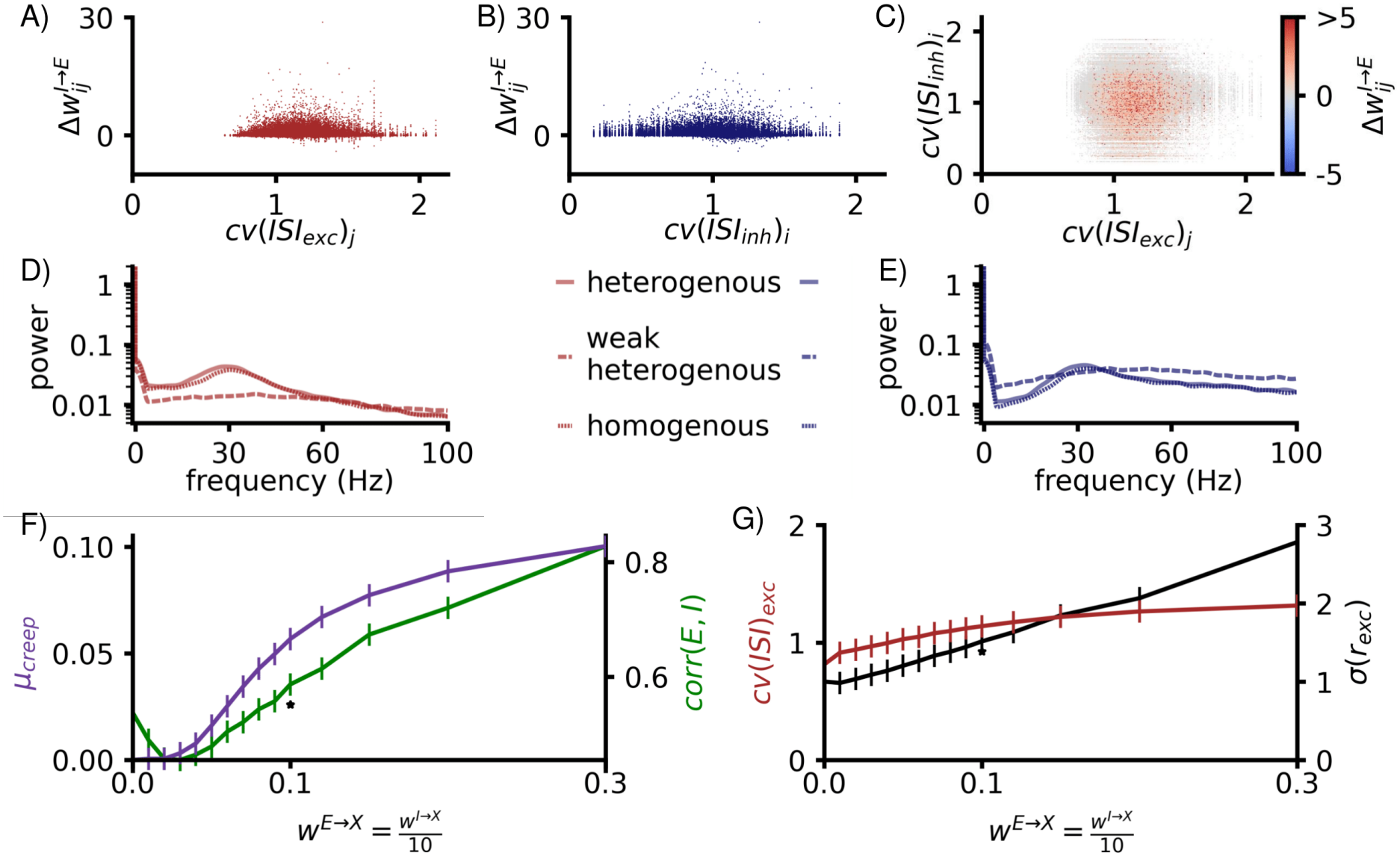
Spike train statistics and weight creep. **A**: In the reference network from Fig. 1, change of every I-to-E weight between 24 h and 96 h as a function of the coefficient of variation of the inter-spike-interval, *cv*(*ISI*), of the postsynaptic (excitatory) neuron. **B**: In the reference network from Fig. 1, change of every I-to-E weight between 24 h and 96 h as a function of the *cv*(*ISI*) of the presynaptic (inhibitory) neuron. **C**: Combination of A and B: *cv*(*ISI*) of the presynaptic neuron as a function of the *cv*(*ISI*) of the postsynaptic neuron for every I-to-E weight, color-coded by the weight change. **D**: Power spectrum of the population excitatory firing rate over the last 2 min of simulation (logarithmic y-axis). The population firing rate is computed over consecutive 1 ms windows. Three networks are considered: reference (Fig. 1, solid lines), weak recurrent (Fig. 4, dashed) and homogeneous (Fig. 5D, dotted). **E**: Same as D, but for inhibitory neurons. **F**: Sweep over recurrent strengths, as shown in Fig. 4E. The mean creep (purple) is shown along the Pearson correlation coefficient between the excitatory and inhibitory population firing rates computed in D and E (green). The star denotes the correlation coefficient for the homogeneous network from Fig. 5D. **G**: In the recurrent strength sweep, the mean *cv*(*ISI*) of the excitatory population (red), as well as the standard deviation of the population firing rate of the excitatory population (black), as computed in D. The star denotes the values for the homogeneous network from Fig. 5D.

**Supp Fig. 8.**
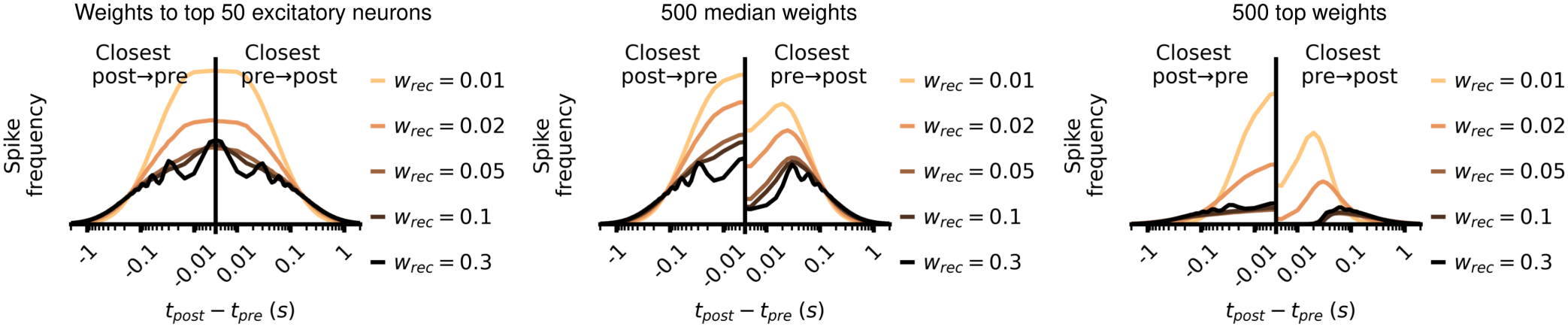
Cross-correlograms with the nearest spikes only depend on the presynaptic firing rate. Same analysis as in Fig. 6C, but for each postsynaptic spike only the closest preceding and the closest following presynaptic spikes are considered (logarithmic x-axis). Networks from the sweep over recurrent strengths (*w*_rec_, the x-axis of Fig. 4E) are compared for three groups of I-to-E synapses: the incoming weights onto the top 50 excitatory neurons, the 500 median weights and the 500 top weights. The lags depend on the presynaptic firing rate, which is higher for weak-recurrent networks (11 Hz for *w*_rec_ = 0.01 and 5 Hz for *w*_rec_ = 0.3).

## Supplementary tables

